# High precision and frequency dietary intake and microbiome data from hematopoietic cell transplantation patients

**DOI:** 10.64898/2026.12.14.773579

**Authors:** William Jogia, Anqi Dai, Mirae Baichoo, Nicholas R. Waters, Miguel-Angel Perales, Peter A. Adintori, Robert R. Jenq, Marcel R. M. van den Brink, Jonathan U. Peled, Jonas Schluter

**Author notes:** These authors jointly supervised this work: Marcel R.M. van den Brink, Jonathan U. Peled, Jonas Schluter.

## Abstract

Diet is a well-appreciated source of variance in human gut microbiome compositions, yet quantification of diet-microbiome associations is limited in part by a lack of longitudinal, high-resolution datasets with precisely recorded meal information. Here, we provide dietary records and longitudinal microbiome samples from inpatients undergoing hematopoietic cell transplantation under close supervision. The data comprise 9,419 meals, representing 40,702 consumption events of 622 food items by 173 patients, together with 1,009 stool samples sequenced with 16S rRNA gene sequencing, 320 of which were also sequenced with shotgun metagenomics. We categorized eaten foods by two schemes: What We Eat in America and the Food and Nutrient Database for Dietary Studies, the latter of which imputes macro- and micronutrient content for each food item. We provide tables of microbiome samples including diversity metrics, relative abundance, metabolic pathway analysis, and inferred *in situ* replication rates, as well as patient metadata including medication exposures. Finally, we provide examples of how these data may be analyzed, enabling investigators to study diet and diet-drug interactions with microbial compositions in highly dynamic microbiomes of HCT patients.

## Background & Summary

Variation in human gut microbiome composition is associated with human health, and diverse aspects of microbial ecology and host mechanisms are linked to microbiome dynamics^1,2^. One key determinant of microbiome composition, and an attractive avenue for microbiome modulation, is diet^3–6^. A significant challenge in associating dietary intake with microbiome changes is the lack of sufficiently large, longitudinal, precise, high-resolution datasets, with many studies relying on retrospective questionnaires and limited longitudinal sampling^7^. Longitudinal data of the complete dietary intake paired with longitudinal microbiome sampling (via the stool) would enable the generation of testable hypotheses for interventional dietary trials targeting the microbiome.

To this end, we herein compiled a longitudinal dataset that comprises 9,419 meal records and 1,009 stool samples along with clinical metadata from patients hospitalized to undergo allogeneic hematopoietic cell transplantation (allo-HCT) at Memorial Sloan Kettering Cancer Center (MSKCC). These data were the basis of our recent study^8^, where we matched dietary intake to subsequent microbiome features by taking the average consumption of Food and Nutrient Database for Dietary Studies (FNDDS) food groups over the 2 days preceding each fecal sample and correlated it with key ecological metrics. We observed that intake of the “Sugars, Sweets, and Beverages” food group, or total sugar (calculated from food item macronutrients) correlated with a reduction of microbiome α-diversity in the context of broad-spectrum antibiotic exposure as compared to broad-spectrum antibiotics alone.

We previously published two other HCT patient microbiome dataset descriptors, one comprising over 10,000 samples profiled by 16S rRNA gene sequencing^9^, and another with complementary deep shotgun metagenomics of 395 samples^10^. Here, we expand this body of publicly available data on HCT patients’ microbiome states with microbiome data from 158 novel patients who were not included in these prior data sets and their high-precision, high-temporal-frequency meal records (173 patients with dietary records).

It is important to note the key features and limitations of microbiome data derived from allo-HCT patients. Firstly, HCT patient microbiomes are highly disrupted^11,12^. All patients in our cohort received prophylactic antibiotics (primarily fluoroquinolones), and many received broad-spectrum antibiotics either empirically (for suspected infection) or therapeutically (for confirmed infection). Broad-spectrum antibiotics exposure can be a major source of variance in microbiome α-diversity^8,13^, in addition to inflammation and tissue damage associated with chemotherapy^14^ and other non-antibiotic medications to which the patients are exposed^15^. Furthermore, the gut microbiome is modulated by the host immune system, and HCT therapy arguably represents the most intense intentional immune-system perturbation in clinical medicine. Pre-transplantation, patients undergo conditioning treatment to deplete their lymphohematopoietic system to prepare for the arrival of new hematopoietic stem cells. Post-transplantation, patients receive immunosuppressive treatments to prevent graft versus host disease, and engraftment takes around two to four weeks (median of 12 days in this cohort), as measured by the reconstitution of neutrophil counts in the blood^16^. These concurrent treatments are a challenge for the interpretation of diet-microbiome associations. In our prior study, we therefore carefully accounted for important clinical confounders, which are resolved in the data described herein. Finally, as the data are observational, symptom severity may affect food choice (e.g., what can be tolerated) or a patient’s ability to eat (e.g., mucositis), which could constitute a confounder for some research questions^17^.

This compilation of paired longitudinal microbiome and dietary intake data from allo-HCT patients is presented to facilitate future investigations of diet-microbiome interactions. To this end, after a brief overview of the data modalities and resolution, this data descriptor guides readers through the available data with example analyses, consisting of comparisons between food item categorizations, metadata-labeled dimensionality reductions of the microbiome data, and additional functional analyses including metabolic pathway abundances and *in situ* bacterial replication activities inferred from shotgun metagenomic sequences.

## Methods

### Human participants and metadata

In this cohort study of adult allo-HCT recipients at Memorial Sloan Kettering Cancer Center in New York between 2017 and 2022, eligible participants had been admitted for an allogeneic hematopoietic cell transplantation and had consented to an institutional biospecimen-collection protocol, as described in our recent study^8^. Three times per week, we invited patients who had been recently admitted for allo-HCT to participate in dietary-intake collection.

### Meal records

The hospital kitchen commercial computer system (Computrition, Bedford, MA) was configured to provide a printout that accompanied each meal tray to the bedside upon which patients were asked to indicate, immediately after each meal, whether they consumed 0, 25%, 50%, 75% or 100% of each item they ordered for that meal. These instruments were collected by a dietitian or other research team members thrice weekly, during which missing entries were completed at the bedside along with encouragement to sustain motivation with the project. Consumption data were entered into the kitchen software, which was linked to the recipe and mass of each item. Data were manually vetted by a research dietitian for quality control (e.g., grossly implausible kilocalorie values resulting from sporadic typographic errors in the hospital kitchen records). Habitual dietary patterns prior to admission were not surveyed; the analysis was focused on inpatient dietary intake.

An eight-digit food code was assigned to each unique food item according to the classification of the Food and Nutrient Database for Dietary Studies (FNDDS). The numeric codes are structured such that subsequent numeral positions differentiate foods within larger groups. For example, in the food code 14109010 for Swiss cheese, the first digit “1” denotes milk and milk products, the second digit “4” denotes cheeses, and each subsequent digit conveys progressively higher-resolution classifications of foods. We removed the water content from the foods’ total weight before analysis and provide both total and dehydrated weights here. To compute the dehydrated weight of consumed foods, we subtracted the water content, derived from FNDDS water fractions, from the total food weight. However, for enteral nutrition, which is administered as a liquid and lacks a standardized total weight in grams, we employed an additive approach. The dehydrated weight for these enteral formulations was calculated by summing the total gram weight of their protein, fat, and carbohydrate components. This approach allows for a more accurate comparison of nutrient intake across individuals and different food types, as it eliminates the variability introduced by water content, i.e., comparing the actual nutrient content, including sugar, rather than the total weight or volume of the food consumed. The presented dataset thus lists the dehydrated weight in grams of FNDDS food items consumed in each meal on each day of hospitalization (refer to diet database, diet_database.csv^18^).

### Food categories and diet phylogenetic distance

A food tree was constructed with 510 of the 622 unique FNDDS items that were consumed by the patients in the two days prior to the collection of each microbiome sample in this cohort (excluding plain bottled water and carbonated water, codes 94100100 and 92410210, respectively), as done before^4^ (https://github.com/knights-lab/Food_Tree). The tree spans nine broad FNDDS food groups, namely, Grain Products (abbreviated here as “grains”), vegetables, “Meat, Poultry, Fish, and mixtures” (abbreviated here as “meats”), “Milk and Milk Products” (abbreviated here as “milk”), “Sugars, Sweets, and Beverages” (abbreviated here as “sweets”), fruits, “Dry Beans, Peas, Other Legumes, Nuts, and Seeds” (abbreviated here as “legumes”), “Fats, Oils, and Salad Dressings” (abbreviated here as “oils”), and Eggs. In some cases, food items not explicitly classified in FNDDS contained ingredients from multiple categories (e.g., milk-based mango smoothie). We addressed this by manually categorizing foods based on which FNDDS food description they fit best to. For example, milk-based mango smoothie, despite having mango in it, fits the description of “11553110 fruit smoothie, with whole fruit and dairy”, therefore it was classified in the “Milk and Milk Products” group. We use the 2015-2016 release of FNDDS for all but two food codes appearing in our data, 83112400 (Creamy Italian dressing) and 83113500 (Ranch dressing), as these were drawn from the 2019-2020 release so as not to collapse the resolution of recorded food items (note, the now-discontinued 83112500, “Creamy dressing”, from the 2015-2016 release was omitted). Faith’s phylogenetic diversity^19^ presented in the technical validation below (Fig. 2) was calculated with the R package Picante’s pd() function^20^ (v1.8.2; R v4.3.2) on the tree built with APE^21^ (v5.8.1; R v4.3.2). We additionally report What We Eat In America (WWEIA) food categorizations, which are released concurrently with FNDDS, and we assigned enteral and the two 2019-2020 FNDDS nutrition codes to their closest match (see wweia_mapping_source column of food_codes.csv^18^).

### Fecal microbiome samples and 16S rRNA gene sequencing

Samples were transported from the inpatient transplant unit to the laboratory via pneumatic tube system at room temperature, promptly refrigerated, and then aliquoted and frozen at −80 °C within one business day. Of the 1744 stool samples collected (n=1744 samples, N=173 patients), 1009 passed our inclusion criteria, which were as follows: We filtered to keep only samples within a defined time period of day −12 to day 50 relative to transplant (leaving n=1223, N=167). We next filtered out samples with fewer than 400 16S rRNA gene sequencing reads (leaving n=1210, N=165) and removed duplicate samples from the same patient on the same day (leaving n=1132, N=165). As our study^8^ specifically focused on the prior 2-day window of dietary intake preceding each stool sample, we filtered out samples that were not preceded by at least one dietary entry (i.e., a single meal) on either of the previous two days (leaving n=1090, N=164). Finally, keeping only samples that were preceded by dietary entries without missing data, we were left with 1009 samples from 158 patients. Although these samples (n=1009, N=158) were the only samples for which we retained processed microbiome DNA sequencing, we provide the dietary information from all patients (N=173; see diet_database.csv^18^).

Microbiome profiling by 16S rRNA sequencing was performed as described in the MSK Molecular Microbiology Facility^15^. Briefly, bacterial cell walls were disrupted, and nucleic acids isolated using silica bead-beating and phenol-chloroform extraction, and the V4-V5 variable region of the 16S rRNA gene was amplified. Amplicons were purified either using a Qiagen PCR Purification Kit (Qiagen, USA) or AMPure magnetic beads (Beckman Coulter, USA) and quantified using a Tapestation instrument (Agilent, USA). No enrichment of microbial DNA was performed. DNA was pooled to equal final concentrations for each sample and then sequenced on the Illumina platform. Of the 1,009 human fecal samples in this study, 42 were sequenced more than once. The median Bray-Curtis distance between distinct microbiome profiles generated from these same samples was 0.01, which was dramatically smaller than the distance between samples from the same patients collected on different days (median value 0.54, p < 0.0001) and also smaller than the distance between samples from different patients (median value 0.89, p < 0.0001). This suggests that much more variation in composition is explained by biological differences than by technical sequencing variation. The median read count was 132,978 and the range was from 1,196 to 8,698,524. The 16S sequencing data were analyzed using the R package DADA2 (v1.16.0) pipeline with default parameters except for maxEE=2 and truncQ=2 in filterandtrim() function^22^, 16S FASTQ files were capped at 10^5^ reads per sample. Here, we deviated from the taxonomic classification detailed in Dai et al.^8^ so that it could be updated to the latest SILVA^23^ database release: amplicon sequence variants (ASVs) were annotated with DADA2’s assignTaxonomy() and assignSpecies() functions (v1.30.0; R v4.3.2) using default parameters and the SILVA database as reference (v138.2)^23^. Following annotation, any ASV sequences that mapped to eukaryotic components (matching “Mitochondria”, “Chloroplast”, “Eukaryota”, “Eukaryote”, “Eukarya”, “itochon” or “loropla”) or that were unlikely to be bacterial (within Kingdom or Phylum as “NA”) were removed. Finally, as the SILVA v138.2 training uses both “[Ruminococcus] gnavus group” and “Mediterraneibacter” genus designations for the same clade (as manually confirmed with NCBI nucleotide BLAST), we mapped these reads to *Mediterraneibacter* in alignment with the latest conventions^24,25^. These steps were used to generate microbiome_16S.csv^18^ and microbiome_16S_taxonomy.csv^18^.

We report also microbiome α-diversity for each stool sample, which is a single scalar that represents community richness (number of unique ASVs) and evenness (balance of their proportions). We calculated commonly used diversity metrics: the inverse Simpson index^26^, Shannon diversity^27^, and the richness (observed ASVs).

### Whole Metagenomic Shotgun Sequencing

We describe whole metagenomic shotgun sequencing profiles for a subset of the human fecal samples (n=320 retained of 333 sequenced) analyzed in the recent study^8^. DNA extraction and paired-end Illumina sequencing was performed as previously described^15^ (mean read depth: 33.24M reads).

While this data descriptor uses the FASTQ files from the recent study by Dai et al.^8^, we employed a distinct bioinformatic pipeline, detailed here, to generate more comprehensive outputs as ready-to-use tables. Metagenomic sequencing data was preprocessed, assembled, and binned following the Bhatt lab workflows (https://github.com/bhattlab/bhattlab_workflows). Specifically, raw reads were passed through FastQC (v0.11.9; MultiQC v1.11) and deduplicated with hts_SuperDeduper (HTStream, https://github.com/s4hts/HTStream) before trimming with Trim Galore (v0.6.7) to a minimum length of 60 bp and Phred quality score of 30. Host reads were removed with BWA-MEM (bwa v0.7.18-r1243; human reference GRCh37/hg19) and samtools (v1.9) before repeating FastQC/MultiQC on cleaned reads and counting. Contigs were assembled with metaSPAdes (SPAdes v3.15.3) and assessed with QUAST (v5.0.2). MAGs were recovered by mapping reads to their own assembly and binning with MetaBAT2 (v2.15), MaxBin2 (v2.2.7), and CONCOCT (contigs cut to 10 kb fragments; v1.1.0) and combined with DAS_Tool (with diamond search engine and default score threshold of 0.5; v1.1.2). Bin quality control was assessed with CheckM (v1.1.3) and QUAST (v5.0.2), where quality score = completeness – 5 × contamination, and high-quality bins defined as ≥ 90% complete, ≤ 5% contaminated, with N50 ≥ 10 kb, ≤ 500 contigs, and ≥ 5X coverage as per Nayfach et al.^28^. Gene prediction was performed with Prokka (including Aragorn for tRNA counts; v1.14.6). Bins were assigned taxonomy with Kraken2 (v2.0.9beta) using the standard capped (16GB) Kraken2 database (Standard-16, 5 June 2024 release, k2_standard_16gb_20240605) and by taking the lowest common ancestor of taxa covering ≥ 66% of each bin’s length. Lastly, *in situ* replication rates were inferred in two ways. Firstly, they were calculated with iRep^29^ (v1.1.7) for each DAS_Tool bin, using only reads from each sample that aligned to the bin with Bowtie2 (v2.4.1); provided as shotgun_irep_bins.csv^18^). Secondly, growth rates were estimated with the assembly-free Pilea method^30^ (v1.3.8) from cleaned reads after host removal. Samples were profiled against the Pilea database of GTDB R232 representative bacterial species (k=31, s=250, w=25,000) using default filters (median per-window coverage ≥ 5X, ≥ 75% of windows covered, ≥ 25% of sketched k-mers contained). This provided peak-to-trough ratio (PTR) and log2(PTR) for 523 GTDB reference genomes (provided as shotgun_pilea_ptr.csv^18^).

Taxonomic profiling for each sample was performed in two ways, using k-mer-based methods (Kraken 2^31^ + Bracken^32^) and marker-gene-based methods (MetaPhlAn 4^33^). From cleaned paired-end reads after host removal, we followed the kraken2_classification pipeline (https://github.com/bhattlab/kraken2_classification), classifying reads with Kraken2 (v2.1.2; paired mode, confidence threshold 0.0) against the standard capped (16GB) database used above for bin labels. Species abundances were re-estimated with Bracken (v2.8; read length 150 bp, minimum 10 reads per taxon). Per-sample data provided (shotgun_bracken_species_reads.csv and shotgun_bracken_genus_reads.csv^18^) report read counts, from which relative abundance can be derived (e.g., as a percent of classified reads per sample). Reads assigned to Chordata were removed, but no relative abundance filter was enforced. MetaPhlAn 4 marker-gene taxonomy was run together with HUMAnN 3^34^ from a single container (biobakery/humann:3.9) to quantify and annotate metabolic pathways simultaneously. Cleaned forward and reverse reads from each sample were concatenated into a single FASTQ (HUMAnN does not use pairing; unpaired reads excluded), and taxonomic profiling was performed with MetaPhlAn v4.1.0 with the HUMAnN 3.9-compatible database (mpa_vJun23_CHOCOPhlAnSGB_202403) and default parameters.

Taxonomy was passed to HUMAnN v3.9 (with the “--taxonomic-profile” argument), which performed the default tiered search, by (1) nucleotide alignment (Bowtie2) against ChocoPhlAn pangenomes (v201901_v31) of detected species and by (2) a translated protein search (DIAMOND) of reads that did not align against UniRef90 (v201901b). This gave UniRef90 gene-family abundances (provided as compressed files as shotgun_humann3_genefamilies_uniref90_rpk.tsv.gz and shotgun_humann3_genefamilies_uniref90_cpm.tsv.gz^18^), MetaCyc pathway abundances in reads-per-kilobase, and pathway coverage. We merged tables with “humann_join_tables” and normalized to relative abundance and copies-per-million (CPM) with “humann_renorm_table” (provided as shotgun_humann3_pathabundance_relab.csv and shotgun_humann3_pathabundance_cpm.csv^18^). Finally, we regrouped UniRef90 gene families to KEGG Orthology (KO) and Pfam, provided as shotgun_humann3_genefamilies_ko_rpk.csv, shotgun_humann3_genefamilies_ko_cpm.csv, shotgun_humann3_genefamilies_pfam_rpk.csv and shotgun_humann3_genefamilies_pfam_cpm.csv^18^.

### Data Records

Samples and metadata:

• samples.csv: overview of sample metadata

sampleid: unique stool sample identifier
pid: anonymous patient identifier
sdrt: stool sample collection day relative to transplant day
conditioning_intensity: intensity level (3 levels) of the patient conditioning regimen
has_16S: whether this sample has 16S rRNA gene sequencing data
sra_run_16S: NCBI SRA run accession for the 16S library
has_shotgun: whether this sample has shotgun metagenomic data
sra_run_shotgun: NCBI SRA run accession for the shotgun library
biosample_shotgun: NCBI BioSample accession for the shotgun library
bioproject_16S: NCBI BioProject accession for the 16S library
bioproject_shotgun: NCBI BioProject accession for the shotgun library
n_fastq_pairs_shotgun: number of raw paired FASTQ files for the shotgun library (sequenced on multiple flowcells if >1)
reads_16S: total 16S reads retained for this sample after DADA2 processing
reads_shotgun_raw: raw shotgun read pairs before preprocessing
reads_shotgun_clean: shotgun read pairs after deduplication, trimming, and host removal
abx_broad_2d: exposure to the broad-spectrum antibiotics in the 2 days prior to collection
tpn_2d: total parenteral nutrition in the 2 days prior to collection
en_2d: enteral nutrition in the 2 days prior to collection
• patients.csv: patient metadata and clinical features

pid: anonymous patient identifier
age_years: patient age
sex: patient sex
disease: simplified primary disease (e.g., “AML”, “MDS/MPN”)
graft_source: graft source (“Unmodified”, “TCD” for T-cell depleted by means of *ex vivo* CD34 selection, or “Cord” for umbilical cord blood)
gvhd_prophylaxis: GVHD prophylaxis (“CNI-based” for calcineurin-inhibitor based, “PTCy-based” for post-transplant cyclophosphamide, or “TCD” for T-cell-depleted by means of *ex vivo* CD34 selection)
engraftment_day: day of neutrophil engraftment (the first of three consecutive days where the absolute neutrophil count exceeds 500 cells/µl)
length_of_stay_days: total length of the transplant hospital admission (includes pre-transplant conditioning, typically commencing 5 to 15 days before transplant, through discharge)
conditioning_intensity: intensity level (3 levels) of the pre-transplantation conditioning regimen (in increasing order of intensity: “nonablative” for nonmyeloablative, “reduced” for reduced-intensity conditioning, and “ablative” for myeloablative)
has_stool_samples: whether this patient has at least one stool sample
has_diet_records: whether this patient has at least one food record
n_stool_samples: number of stool samples from this patient
n_samples_16S: number of samples with 16S rRNA gene sequencing
n_samples_shotgun: number of samples with shotgun metagenomic sequencing
n_diet_records: number of individual food item records
• sequencing_files.csv: sequencing information, including samples that were sequenced more than once

sampleid: unique stool sample identifier assay: sequencing assay (16S or shotgun)
sra_run: NCBI SRA run accession
biosample: NCBI BioSample accession
bioproject: NCBI BioProject accession
run_index: index of the sequencing run for this library (1 or 2, where >1 means the library was sequenced more than once)
sequencing_pool: sequencing pool/submission identifier
flowcell: flowcell identifier
fastq_r1: forward-read FASTQ filename submitted to SRA
fastq_r2: reverse-read FASTQ filename submitted to SRA

Dietary records:

• diet_database.csv: detailed meal intake data for 173 patients

Meal: meal category (e.g., breakfast)
Food_NSC: food name
Unit: unit of measurement for food quantity (e.g., ounce)
fdrt: food day relative to transplant day
Por_eaten: portion of food consumed
Food_code, description: food code and description from the FNDDS
Calories_kcal: caloric content of the consumed portion
total_weight: weight as-consumed, i.e., wet weight, in grams (converted from portion and recorded unit)
Protein_g, Fat_g, Carbohydrates_g, Fibers_g, Sugars_g: gram weight of each macronutrient in the consumed portion
dehydrated_weight: total weight of the consumed portion minus water weight
pid: anonymous patient identifier
• food_codes.csv: FNDDS and WWEIA mapping and descriptions

food_code: FNDDS food code
description: description for that food code, includes non-FNDDS descriptors
fndds_description: FNDDS description of food codes
food_group_9: FNDDS food group
wweia_category_code: WWEIA category code
wweia_category_description: description of the WWEIA category
wweia_mid_level: middle-level WWEIA hierarchical categorization
wweia_top_level: highest-level WWEIA categorization
wweia_mapping_source: direct from WWEIA release or manual replacement
is_water: binary for codes considered water in this data descriptor’s analysis
is_enteral_formula: binary for enteral formulae
n_records: number of records where food appears
n_patients: number of patients that consumed the food
n_meals: number of meals in which the food appears
total_weight_g: total (wet) weight consumed in the data set
dehydrated_weight_g: total dehydrated weight consumed in the data set
• fndds_nutrients.csv: FNDDS nutrient values (per 100 g) for 617 of the 622 food codes (excludes the enteral formulas not in FNDDS)

food_code: FNDDS food code
fndds_release: release from which the nutrient values were sourced (2015-2016, but 2019-2020 for 83112400 and 83113500)
energy_kcal, protein_g, total_fat_g, carbohydrate_g, fiber_total_dietary_g, sugars_total_g, water_g: energy, the five macronutrients, and water (per 100 g of food)
other columns: further 58 nutrients (per 100 g)
• food_tree_nodes.csv: nodes of the food tree used in analysis of this data descriptor (510 of the 622 foods that were consumed in the prior 2 days relative to a stool samples)

node: node in the food tree parent: current node’s parent node
depth: node depth (0 for root, 8 for tip)
is_tip: whether or not this node is the tip (depth 8)
fndds_name: FNDDS group name, where available at depths 1-4; food descriptions for tips are in food_codes.csv
branch_length: for this tree, arbitrary length of 1 for each edge, 0 for the root
• food_tree.newick: food tree described in food_tree_nodes.csv

tips: 8-digit FNDDS food codes for 510 foods consumed in the prior 2 days relative to a stool sample
internal nodes: labelled by the FNDDS food code prefix (1-7 digits, with root labelled “root”)
branch lengths: 1 for every edge

Microbiome samples, 16S rRNA gene sequencing (n = 1,009 samples from N = 158 patients):

• microbiome_16S.csv: read counts and relative abundance of each ASV in every microbiome sample

asv_key: amplicon sequence variant number
sampleid: sample that contained this ASV
count: number of reads for this ASV in the sample
count_relative: relative abundance of this ASV; count divided by total sample reads in the sample
species, genus, family, order, class, phylum, kingdom: taxonomy of the ASV; “NA” when unclassified
• microbiome_16S_taxonomy.csv: taxonomy of each unique ASV that appears within the microbiome samples

asv_key: amplicon sequence variant number
asv_sequence: sequence of the amplicon
Kingdom, Phylum, Class, Order, Family, Genus, Species: taxonomy of the ASV; “NA” when unclassified
• microbiome_diversity.csv: microbiome α-diversity metrics calculated from 16S rRNA gene sequencing ASVs

sampleid: unique sample identifier
inv_simpson_unrarefied: inverse/reciprocal Simpson index of the sample
shannon_unrarefied: Shannon diversity of the sample
observed_unrarefied: number of unique ASVs in the sample (richness)
total_depth: total reads in the sample
• sequencing_qc_16S.csv: read depth and classified fractions of 16S rRNA gene sequencing

sampleid: sample ID
reads: reads sequenced in the sample
n_asvs: number of unique ASVs detected
frac_unclassified_genus: fraction (of 1.0) of reads with no classified genus
frac_unclassified_family: fraction (of 1.0) of reads with no classified family
frac_unclassified_phylum: fraction (of 1.0) of reads with no classified phylum

Microbiome samples, shotgun metagenomic sequencing (n = 320 samples from N = 83 patients):

• sequencing_qc_shotgun.csv: read counts for each preprocessing step

sampleid: sample ID
sra_run: NCBI SRA run accession
raw_read: read pairs prior to preprocessing
dedup_read: read pairs remaining after deduplication
dedup_frac: fraction of raw read pairs remaining after deduplication
trimmed_reads: read pairs remaining after adapter/quality trimming
trimmed_frac: fraction of raw read pairs remaining after trimming
clean_reads: read pairs remaining after host removal (primary downstream input)
clean_frac: fraction of raw read pairs remaining after host removal
orphan_reads: reads with a discarded mate
orphan_frac: fraction of raw reads that became orphaned
• shotgun_bracken_species_reads.csv: k-mer-based species read counts from shotgun metagenomics

species: name of species
other columns: sample IDs, containing read counts of each species
• shotgun_bracken_genus_reads.csv: k-mer-based genus read counts from shotgun metagenomics

genus: name of genus
other columns: sample IDs, containing read counts of each genus
• shotgun_metaphlan4_abundance.csv: marker-gene-based relative abundance from shotgun metagenomics

clade_lineage: full lineage of clade level (e.g., “k__Bacteria | p__Proteobacteria | c__Gammaproteobacteria” for class Gammaproteobacteria)
clade_name: name of clade (e.g., “Lachnospiraceae”)
rank: taxonomic rank of the clade (e.g., kingdom, phylum, class, etc.)
other columns: sample IDs, containing relative abundances of each listed clade
shotgun_irep_bins.csv: *in situ* replication rates inferred from assembled metagenomes

sampleid: stool sample ID
sra_run: NCBI SRA run accession from which the MAG was recovered
bin: MAG identifier named by DAS Tool
bin_quality: quality tier from CheckM completeness/contamination values, where “3) high quality” = ≥90% complete, ≤5% contamination, N50 ≥10 kb, ≤500 contigs, ≥5X coverage; “2) medium quality” = ≥50% complete, <10% contamination, not high quality; “1) low quality” = <50% complete, <10% contamination; and “0) contaminated” = ≥10% contamination
bin_quality_score: bin quality score (CheckM completeness – 5x contamination)
completeness: completeness estimated by CheckM, percent
contamination: contamination estimated by CheckM, percent
strain_heterogeneity: strain heterogeneity by CheckM, percent
genome_size_mb: assembled bin size in Mb
n50: contig N50, in bp
n_contigs: number of contigs in bin
largest_contig: largest contig length in bin, in bp
coverage: mean read coverage in bin
n_genes: number of genes predicted
n_trna: number of tRNAs predicted
lca_species: lowest common ancestor call of bin
lca_level: taxonomic rank of LCA call
lca_fraction: fraction of contigs supporting LCA call
best_species: best-supported species call
best_level: taxonomic rank of best_species
best_fraction: fraction of contigs supporting
best_species phylum: bin phylum
class: bin class order: bin order
family: bin family genus: bin genus
species_label: species label used from plotting
irep: iRep replication rate (blank if bin failed default iRep QC thresholds)
irep_unfiltered: iRep replication rate, always reported (even if below QC thresholds)
irep_raw_no_gc: iRep value before GC bias correction
irep_r2: R-squared of iRep coverage fit
irep_coverage: mean coverage used by iRep
irep_pct_windows_passing: percent of genome windows passing
iRep thresholds irep_fragments_per_mbp: fragments per Mbp denoting assembly fragmentation
passes_irep_filter: binary, true if bin meets Brown *et al*.^29^ criteria (≥75% complete, ≤2% contamination, ≤175 fragments/Mbp, adequate coverage), more strict than default iRep threshold
shotgun_pilea_ptr.csv: *in situ* replication rates calculated without assembly

sampleid: stool sample ID
sra_run: NCBI SRA run accession
genome: GTDB reference genome against which reads were profiled
gtdb_taxonomy: full taxonomy of the genome
coverage: mean read coverage of the reference genome dispersion: dispersion of the coverage fit
fraction: fraction of the reference genome covered
containment: containment of the reference genome in sample
ptr: peak-to-trough ratio (replication rate estimate)
log2_ptr: log_2_ of the PTR
• shotgun_humann3_pathabundance_relab.csv: relative abundance of MetaCyc pathways from shotgun metagenomics

pathway: MetaCyc pathway name (or unmapped/unintegrated)
other columns: sample IDs with community total pathway abundance expressed as a relative abundance
• shotgun_humann3_pathabundance_cpm.csv: copies-per-million in community total of MetaCyc pathways from shotgun metagenomics

pathway: MetaCyc pathway name (or unmapped/unintegrated)
other columns: sample IDs with community total pathway abundance in copies-per-million (CPM)
• metacyc_pathway_map.csv: mapping of MetaCyc pathway IDs to higher-level groupings (not hierarchical)

pathway_id: MetaCyc pathway ID
pathway_name: name of MetaCyc pathway
superclass_1: highest level superclass grouping
superclass_2: lower-level superclass grouping
• shotgun_humann3_genefamilies_pfam_rpk.csv.gz: Pfam grouped gene-family abundances in reads-per-kilobase (not normalized)

gene_family: PFAM group identifier, or unmapped (reads with no gene family) or ungrouped (gene families with no PFAM assignment)
other columns: sample IDs with reads-per-kilobase of that PFAM (unnormalized HUMAnN output)
• shotgun_humann3_genefamilies_pfam_cpm.csv.gz: Pfam grouped gene-family abundances in copies-per-million (normalized)

gene_family: PFAM group identifier, or unmapped (reads with no gene family) or ungrouped (gene families with no PFAM assignment)
other columns: sample IDs with copies-per-million of that PFAM (normalized over total gene family)
• shotgun_humann3_genefamilies_ko_rpk.csv.gz: KEGG ortholog grouped gene-family abundances in reads-per-kilobase (not normalized)

gene_family: KO group identifier, or unmapped (reads with no gene family) or ungrouped (gene families with no KO assignment)
other columns: sample IDs with reads-per-kilobase of that KO (unnormalized HUMAnN output)
• shotgun_humann3_genefamilies_ko_cpm.csv.gz: KEGG ortholog grouped gene-family abundances in copies-per-million (normalized)

gene_family: KO group identifier, or unmapped (reads with no gene family) or ungrouped (gene families with no KO assignment)
other columns: sample IDs with copies-per-million of that KO (normalized over total gene family)
• shotgun_humann3_genefamilies_uniref90_rpk.tsv.gz: gene-family abundances in reads-per-kilobase (unstratified and unnormalized)

\# Gene Family: UniRef90 gene family, or the unmapped row
other columns: sample IDs with reads-per-kilobase of each gene family (unnormalized HUMAnN output)
• shotgun_humann3_genefamilies_uniref90_cpm.tsv.gz: gene-family abundances in copies-per-million (unstratified and normalized)

\# Gene Family: UniRef90 gene family, or the unmapped row
other columns: sample IDs with copies-per-million of each gene family (normalized over the total gene family)
• shotgun_humann3_sample_totals.csv: per-sample totals of UniRef90 gene-family tables (including the copies-per-million denominator)

sampleid: sample ID
sra_run: NCBI SRA run accession
rpk_total: total gene-family abundance in reads-per-kilobase, including unmapped (denominator for copies-per-million)
rpk_unmapped: reads-per-kilobase without a gene family match
rpk_total_exl_unmapped: total gene-family abundance in reads-per-kilobase, excluding unmapped
unmapped_frac_rpk: unmapped fraction of rpk_total
cpm_total: total copies-per-million across gene families (always 1,000,000 after rounding)
cpm_unmapped: unmapped copies-per-million Patient drug exposures, antibiotics only:
• abx_exposures.csv: anti-bacterial exposures for each patient pid: anonymous patient identifier

drug_name_clean: name of the antibiotic
together: combined drug name with route where available (e.g., vancomycin_IV)
startday: start day of the drug relative to transplantation
stopday: stop day of the drug relative to transplantation, inclusive
drug_category_for_this_study: custom antibiotics category used in the prior study^8^ to classify likelihood of affecting human microbiota^35,36^
• medication_exposures.csv: medication exposures for each patient

pid: anonymous patient identifier
drug_name: name of drug
drug_name_route: drug name with route concatenated
route: route of drug administration (oral, IV, rectal, other; not available for all drugs)
startday: start day of the drug relative to transplantation
stopday: stop day of the drug relative to transplantation, inclusive
drug_category: antibiotic category used in the prior study^8^ (broad_spectrum, fluoroquinolones, other_antibacterials) or not_antibacterial
is_antibacterial: whether the drug is an antibacterial

Data dictionary:

• data_dictionary.csv: description of every column across all tables

file: name of the data table where the column occurs
column: column name
type: data type
description: description of the column

### Data Overview

To illustrate the data modalities, we visualized the trajectory of a single patient, PatientID: 67, across their hospital stay (**Fig. 1**). **Fig. 1a** displays dietary intake, beginning with the pie charts that highlight the resolution of the data, where each pie represents a single meal that contributed to the patient’s daily intake bar (illustrated for 3 representative days), and is itself broken down by food group, with the intake (dry weight) of some specific food items annotated, and the macronutrients listed for two of those specific items on day 2. The Food and Nutrient Database for Dietary Studies (FNDDS) reference provided^18^ contains these five macronutrients and 58 other nutrients for the 617 of the 622 food items consumed by patients in our dataset (the five enteral formulas are not in FNDDS). Below these pie charts, the absolute daily dietary intake is represented by FNDDS and What We Eat in America (WWEIA) food categories, an alternative mapping used in US national nutrition surveys (**Fig. 1b**). **Fig. 1c** shows the timing and types of antibiotics administered. Finally, features of the microbiome composition are displayed (**Fig. 1d**), where the bars above the x-axis display the relative abundance of bacterial families derived from the 16S rRNA gene sequencing of each stool sample (n = 1,009 samples from N = 158 patients), and the bars below the x-axis display the family relative abundance derived from the shotgun metagenomics of a subset of stool samples (n = 320 samples from N = 83 patients). In this patient, striking microbiome changes were observed in concordance with antibiotic exposure; in particular, high relative abundances of *Enterobacteriaceae* and *Enterococcaceae* following oral vancomycin exposure (days 37+).

**Figure 1.**
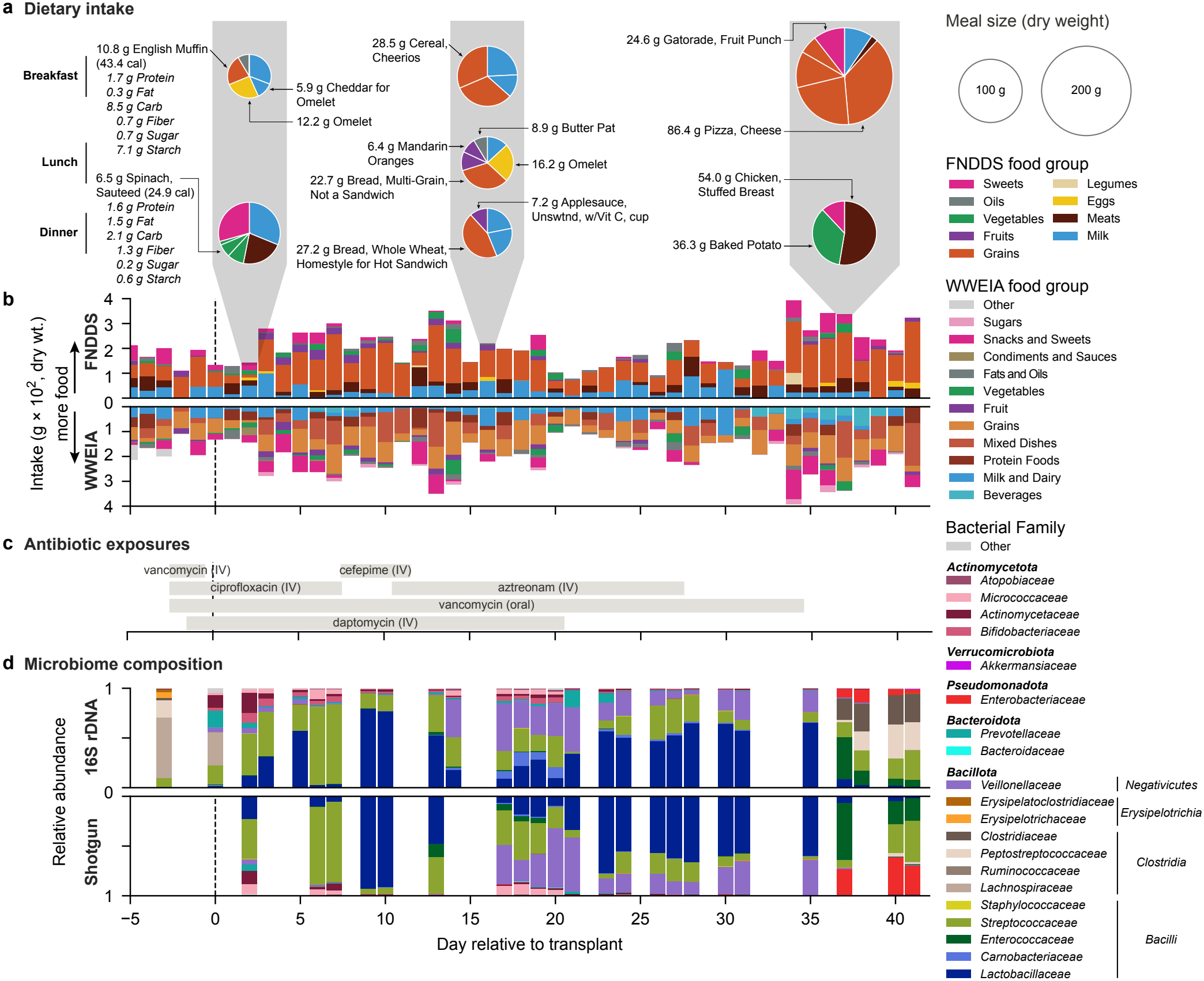
Food-item-level dietary intake, antibiotic exposures, and microbiome sequencing data from a representative patient (pid: 67). a, Dietary intake was measured as the amount of each food item consumed (rounded to the quarter-portion and translated to grams in dry weight) at each meal (n=9419 total meals; labeled Breakfast, Lunch, or Dinner). Macronutrient and other information were obtained by food items’ 8-digit food codes in the USDA Food and Nutrient Database for Dietary Studies (FNDDS), example meals are granularly annotated in the top-left; the size of pie is proportional to total meal weight, color is by FNDDS food group. b, Daily intake in dry weight displayed as stacked bars representing the top-level (lowest resolution) food item categorization via the FNDDS (up, above the x-axis) and the What We Eat in America (WWEIA) food categories (down, below the x-axis). c, antibiotic exposures. d, DNA sequencing of stool samples with 16S rRNA gene sequencing (n=1,009 total samples, N=158 patients) and shotgun metagenomic sequencing (n=320, N=83); colors represent 20 bacterial families, the union between the top 15 for pid: 67 and the top 15 across all patients by mean relative abundance.

### Technical Validation

In the figures that follow we demonstrate analyses that can be performed combining modalities of these data sets.

We first compared the nutritional information organized according to the FNDDS and WWEIA schemes (**Fig. 2**). We performed principal component analysis (PCA) on 9,390 of the 9,419 recorded meals (excluding plain and carbonated water-only meals) represented by dry weight compositions (i.e., summing to 1) of the FNDDS (**Fig. 2a**) and WWEIA (**Fig. 2b**) food categories. As meal inputs were compositional, they lie on a simplex and therefore form a polygon when projected linearly by PCA. The corners correspond to meals composed of a single food group, with the meals lying on the edges in between them (and the streaks pointing inward) composed of a mixture of two groups. The origin represents the average meal composition, so meals near the center are often mixtures. The triangular representation is the result of only three groups projecting far from the origin in the first two principal components, i.e., they are the three food groups that vary most between meals (the other groups are projected near the center and hidden in the cloud of meal data points). Grains, for instance, occupies one of these corners under both categorization schemes. Conversely, FNDDS Sugars, Sweets, and Beverages (“Sweets”), largely corresponds to the WWEIA “Beverages” corner (75% of its dry weight maps to WWEIA “Beverages”, mainly as nutritional beverages, soft drinks, and sport drinks), but is split also into “Snacks and Sweets” and “Sugars”. The schemes therefore generally agree on which types of foods make up meals, while grouping and naming them differently. To assess the differences between these two schemes in providing information about specific meals, we calculated meal-by-meal Bray-Curtis dissimilarity under both FNDDS and WWEIA categorization, where 0 represents perfect similarity, i.e., identical meal compositions and 1 represents complete dissimilarity, i.e., no overlap in meal composition (**Fig. 2c**). Overall, the categorizations showed agreement with respect to the similarity among recorded meals (Spearman *ρ* = 0.496), meaning that any two meals are quantified as comparably (dis-)similar from one another when compared as two FNDDS-encoded meals or two WWEIA-encoded meals (**Fig. 2d**). This can be observed visually by noting the large fraction of meal pairs that under both schemes have no similarity to one another (Bray-Curtis distance equal to 1, observed in 13.3% of all meal pairs, top right corner of **Fig. 2d**). We also noted few instances of complete disagreement regarding meal similarity across the two categorization schemes: 0.5% of pairs have distance 0 in one scheme (i.e., considered identical meals) and distance 1 in the other scheme (i.e., considered completely dissimilar meals, **Fig. 2d** top-left and bottom-right corners). This happens between meals when one classification scheme considers two particular food items part of the same food group, whereas the other does not (e.g. two meals composed of “fruit smoothie with dairy” and “yoghurt with fruit” are considered identical in the highest taxonomy level of FNDDS but completely dissimilar at the highest taxonomic level of WWEIA). WWEIA has more food categories, which introduces asymmetry in the difference between WWEIA and FNDDS estimates of meal dissimilarity.

**Figure 2.**
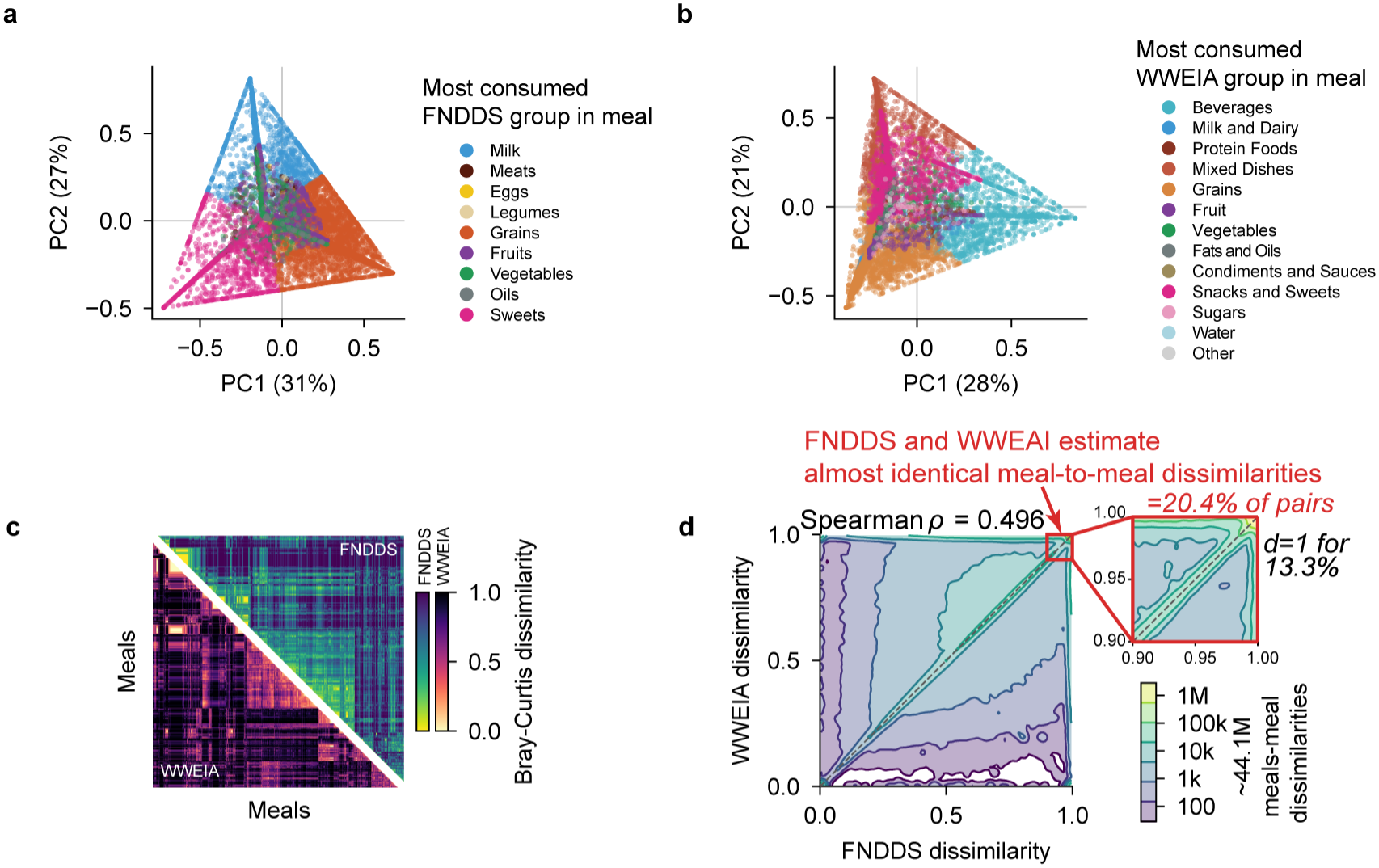
Differences in FNDDS and WWEIA categorization across meals. a, Representation of the first two principal components from a principal component analysis performed on meals represented by dry weight composition of the FNDDS food categories, where the corners of the triangle represent the three food groups that are most variable between meals. **b,** As (a), but performed on meals represented by dry weight compositions of the WWEIA food categories. **c,** Meal-by-meal Bray-Curtis dissimilarity calculated using either FNDDS (top-right) or WWEIA (bottom-left) categorizations. **d,** Contour plot of meal-by-meal distances in (c) categorized by WWEIA versus FNDDS food groups. n=9,390 meals (∼44.1M meal pairs); both classifications largely agree on meal-to-meal dissimilarities. N=173 patients throughout; 29 water-only meals dropped from analysis.

We next visualized the microbiome compositions as measured by 16S rRNA gene sequencing using the TaxUMAP method^11^, a dimensionality-reduction technique based on the UMAP algorithm^37^ that incorporates taxonomic information for visualizing compositional differences with user-defined emphasis on specific taxonomic levels (**Fig. 3**). In **Fig. 3a**, each sample is labelled by the family of its most abundant ASV; samples dominated by ASVs of the same bacterial family tend to cluster together. With this TaxUMAP object, we can incorporate and visualize metadata, including single-patient trajectories (as shown for PatientID=67, as in **Fig. 1**). In **Fig. 3b-c,e**, we colored samples by category of antibiotic exposure in the two days prior to each sample, by microbiome α-diversity, and by the diversity of dietary intake over the prior two days. This highlights that regions on the TaxUMAP that are associated with broad-spectrum antibiotic exposure (defined as piperacillin/tazobactam, carbapenems, cefepime, linezolid, oral vancomycin, and metronidazole, as per our recent study^8^; **Fig. 3b**) correspond to the regions with low microbiome α-diversity (**Fig. 3c**). In our prior work we reported an interaction between dietary sweets intake and broad spectrum antibiotics exposure in the prior 2 days that was associated with a greater reduction in α-diversity^8^; these findings were based on the inverse Simpson index^26^ (Hill number of order q=2). The Hill number, which is the effective number of taxa, can be used to express α-diversity metrics, where the order q represents how strongly weighted the taxa are by their relative abundance. At q=0, each taxon counts equally, i.e., observed richness; at higher values of q, abundant taxa carry increasingly more weight (and rare taxa less), i.e., evenness is increasingly emphasized (q=1 is the exponential of Shannon entropy^27^ and q=2, the inverse Simpson index). In **Fig. 3d**, we show robustness of this antibiotics-sweets association for three α-diversity metrics from q=0 to q=2 on their natural log scales (log observed richness, Shannon entropy, and log inverse Simpson), where antibiotics-sweets interaction effects are comparable as proportional changes in the effective number of taxa. Complementarily, the TaxUMAP visualizes regions with *Enterococcaceae* as the family of the dominant ASV, showing that they are in the same location as low microbiome α-diversity samples (**Fig. 3a** and **3c**), consistent with our previous study showing a negative correlation between centered-log ratio transformed *Enterococcus* relative abundances and diversity^8^.

**Figure 3.**
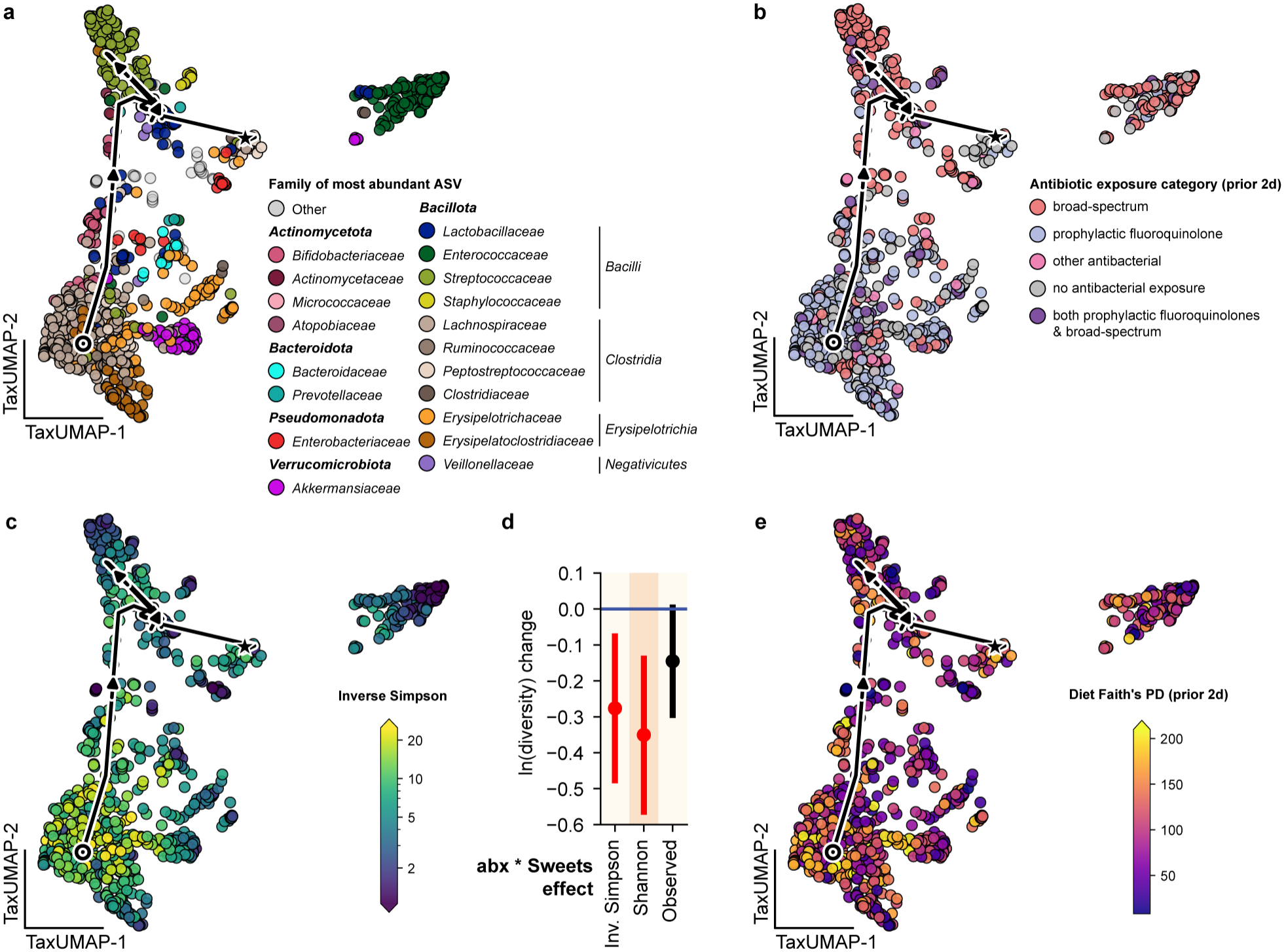
TaxUMAP of 16S rRNA gene amplicon sequencing of microbiome samples. The TaxUMAP algorithm^11^ with default settings (equal weights for Phylum, Family, and ASV) was used to generate embeddings of all microbiome samples sequenced by 16S rRNA gene sequencing. Individual samples are colored by: **a,** the family of the most abundant ASV, **b,** the antibiotic exposure categories used in our recent study^8^, **c,** microbiome α-diversity (inverse Simpson index^26^), and, **e,** the dietary diversity (Faith’s phylogenetic diversity^19^). In (b) and (e), exposures (to antibiotics or diet) include the 2 days prior to each microbiome sample. Overlayed lines show the trajectory of a single patient (pid: 67) from their first sample (day −3, circle) to last sample (day 41, star). **d,** posterior means and 95% credible intervals of the “Sweets” food group–broad-spectrum antibiotics interaction from Bayesian regressions predicting microbiome α-diversity from food groups and clinical covariates. Model formula was that used in our prior study^8^ extended to three different measures of microbiome α-diversity, changing only the chemotherapy intensity prior mean (representing a global intercept; 2.5 for the Shannon model, 4.5 for Observed Richness), and the Shannon outcome, which was not log-transformed (existing on the natural log scale already); posteriors sampled with brms^39^ and CmdStanR^40^ across 4 chains with 1000 warmup iterations and 2000 samples each. n=1009 samples, N=158 patients throughout. Color scale for (c) and (e) spans the 2^nd^ to 98^th^ percentiles.

Moreover, in calculating dietary diversity (Faith’s phylogenetic diversity; **Fig. 3e**), it may be observed that higher dietary diversity associates with higher microbiome α-diversity. However, these visualizations also suggest that dietary diversity alone is unlikely the major explanation of variance in microbiome composition and diversity, suggesting that diet would have to be analyzed at higher resolution and concurrently with other sources of variation, including antibiotics exposures, which this data descriptor intends to facilitate.

Next, we analyzed shotgun metagenomic data (n = 320 samples from N= 83 patients) for metabolic pathway composition and *in situ* replication rates. For PatientID=67, we visualized the trajectory of MetaCyc^38^ pathway classes throughout their hospital stay as quantified using HUMAnN 3^34^ (**Fig. 4a**). While we observed a less volatile pathway composition in this patient over time compared with the volatile taxonomic composition (**Fig. 1**), it should be noted that only a minority of reads mapped to MetaCyc pathway classes (**Fig. 4a**; fraction of total reads, right axis), and that this apparent stability may in part be attributed to the generality of these pathway classes. We provide these data, unstratified for the whole-community (predominantly bacterial) as gene families and MetaCyc pathways, and as regrouped KEGG ortholog (KO) and Pfam groups. Lastly, we inferred *in situ* replication rates using two alternative methods based on the peak-to-trough ratio (PTR): from assembled metagenomes with iRep^29^, and with a recent assembly-free method, Pilea^30^ (**Fig. 4b**). While the most prevalent species’ PTRs could be calculated with Pilea in more samples than with iRep (e.g., 111 samples with *Streptococcus thermophilus* PTRs from Pilea versus 44 from iRep), comparisons between these methods should be made with care, as iRep uses NCBI taxonomy while Pilea uses GTDB (**Fig. 4b**).

**Figure 4.**
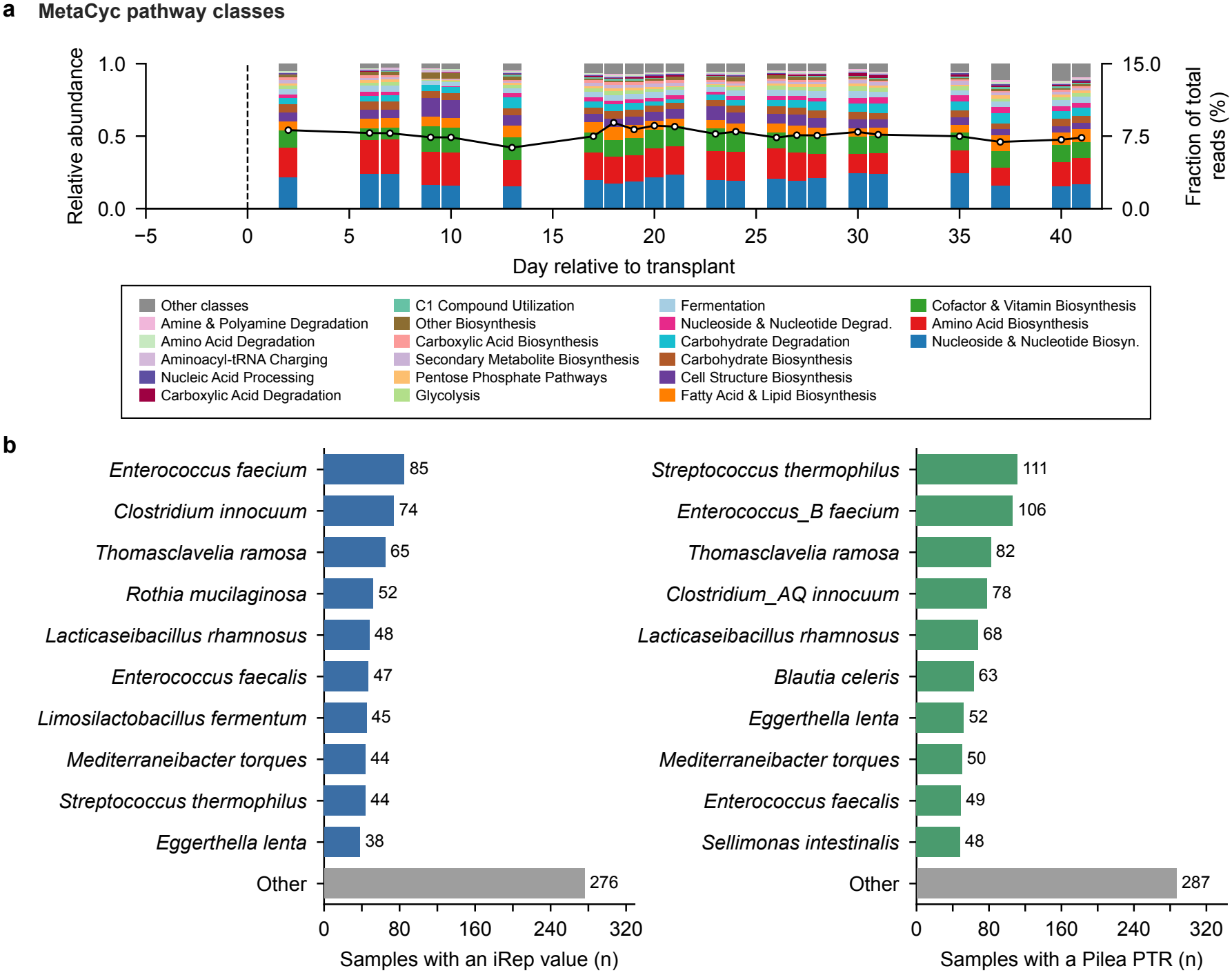
Metabolic pathway relative abundance and *in situ* replication rate estimates from shotgun metagenomic sequencing of microbiome samples. a, Relative abundance of the 20 most abundant MetaCyc pathway classes^38^ (level 2) by HUMAnN 3^34^; right y-axis displays the fraction of total reads successfully mapped to MetaCyc pathways. **b**, Number of samples in which *in situ* replication rate could be inferred using peak-to-trough ratio methods for each of the top 10 most prevalent species and all other species with the iRep^29^ (assembly-based, left) or Pilea^30^ (assembly-free, right) algorithms. n=320 samples, N=83 patients throughout. The numerals to the left of the bars indicate the number of samples in which a replication rate could be inferred for the indicated organism.

Here we present the repositories for these longitudinal data on dietary intake and microbiome dataset collected from allo-HCT patients at Memorial Sloan Kettering Cancer Center (n = 9,419 meals from 173 patients, 1,009 16S rRNA gene-sequenced microbiome samples from 158 patients, and 320 shotgun metagenomic-sequenced microbiome samples from 83 patients). Meal data comprise food-item-level records at every meal, for which we provide dehydrated weights and nutritional information. We provide processed and analyzed microbiome data describing diversity, taxonomy, and microbiome function, as well as clinical metadata describing patient characteristics, HCT conditioning, and medication exposures. The extreme perturbations accompanying allo-HCT that make this dataset informative in the study of microbial ecology and host-microbiome interactions also underscore the important caveat that observational datasets can be confounded by measured and unmeasured variables. Diet is just one of many sources of variation (e.g., conditioning regimen, transplantation, antibiotics)^8,11,12,14,16^, and notably, all patients were treated at a single center. These limitations notwithstanding, close monitoring of patients in this study provides an opportunity to study diet-host-microbiota interactions under perturbation, which may reveal biologically meaningful dynamics, especially in a patient setting where interventions could be critically important.

## Supporting information

abx_exposures.csv

data_dictionary.csv

diet_database.csv

fndds_nutrients.csv

food_codes.csv

food_tree_nodes.csv

food_tree.newick.txt

medication_exposures.csv

metacyc_pathway_map.csv

microbiome_16S_taxonomy.csv

microbiome_16S.csv

microbiome_diversity.csv

patients.csv

samples.csv

sequencing_files.csv

sequencing_qc_16S.csv

sequencing_qc_shotgun.csv

shotgun_bracken_genus_reads.csv

shotgun_bracken_species_reads.csv

shotgun_humann3_genefamilies_ko_cpm.csv.gz

shotgun_humann3_genefamilies_ko_rpk.csv.gz

shotgun_humann3_genefamilies_pfam_cpm.csv.gz

shotgun_humann3_genefamilies_pfam_rpk.csv.gz

shotgun_humann3_genefamilies_uniref90_cpm.tsv.gz

shotgun_humann3_genefamilies_uniref90_rpk.tsv.gz

shotgun_humann3_pathabundance_cpm.csv

shotgun_humann3_pathabundance_relab.csv

shotgun_humann3_sample_totals.csv

shotgun_irep_bins.csv

shotgun_metaphlan4_abundance.csv

shotgun_pilea_ptr.csv

## Data Availability

Data are available as CSV files in the supplement, and raw data accession numbers are listed where appropriate.

## Code Availability

Code used to process data and generate figures will be made available in a public repository in a revised version of this preprint.

## Author Contributions

W. J. and J.S. wrote the manuscript with edits from J.U.P.; W.J., A.D., M.B., M.-A.P., P.A.A., and R.R.J. contributed to the data compilation; W.J., J.S., J.U.P conceived the analyses. W.J. performed the analyses. W.J. and N.R.W. compiled the growth rate estimates; J.U.P., M.v.d.B. and J.S. jointly supervised the work.

